# Retained introns are the main source of transposable element sequences in bread wheat mRNA

**DOI:** 10.64898/2026.12.22.776178

**Authors:** Liel Gribun, Ibrahim kashkush, Khalil Kashkush

## Abstract

Transposable elements occupy roughly 85% of the bread wheat (*Triticum aestivum*) genome, and their sequence appears routinely in messenger RNA. Genome-scale surveys have not asked whether the element sequence in a gene’s transcript follows that in its DNA. Across 311 public RNA sequencing libraries (62.2 million reads, 489,077 of them element-derived) and 18 libraries generated here (1,075.3 million read pairs), it does not. Of three candidate signals tested against this control, two survive. Genes that build and remodel chromatin are strongly depleted of element sequence in their transcripts (odds ratio 0.51 against matched controls, *p* = 1.6e^-08^), a depletion holding in all 14 cultivars and strengthening to 0.25 among uniquely mapping reads. Asked the same way about their DNA, the depletion is not significant (odds ratio 0.82, *p* = 0.08), and, by base pair, their exons carry element sequence at the genome-wide rate (9.63% vs. 9.24%). Most element sequences in these transcripts sit in retained introns: of element-derived reads mapped to genes, 73% are intronic in the public set and 88% in ours, falling in introns 21 and 53 times more often, respectively, than ordinary reads from the same libraries. The third signal, a 2.56-fold excess in 3’ over 5’ untranslated regions, is matched by ordinary reads (2.85-fold) and tracks sequencing coverage along transcripts. How much of an element sequence a wheat gene carries in its DNA predicts little about how much reaches its messenger RNA; what predicts it is whether the introns that hold that sequence are spliced out.

---

Transposable elements make up some 85% of the 16 Gb bread wheat genome and are distributed unevenly along its chromosomes (Daron et al. 2014; IWGSC 2018). Their sequence is found in the transcripts of a large fraction of wheat genes, and the field has read this mainly as evidence that elements donate regulatory sequence. Recent wheat work supports that reading directly: TE-derived enhancer-like elements drive spike-specific, subgenome-biased expression (Xie et al. 2023), and elements shape both convergent and divergent transcription between the three subgenomes (Zhang et al. 2022). The idea has deeper roots in single-locus demonstrations that activating a retrotransposon changes the expression of its neighbor (Kashkush et al. 2003), in the distribution of miniature inverted-repeat elements around wheat genes (Keidar-Friedman et al. 2018), and in surveys relating gene-body insertions to the balance of homoeolog expression (Bariah et al. 2023; Gribun and Kashkush 2026a). Element expression itself varies with genotype in wheat (Laudencia-Chingcuanco and Fowler 2012) and differs sharply between families in maize (Anderson et al. 2019).

A genome-scale survey, however, carries an ambiguity that single-locus work does not. A transcript may contain TE sequences because an element provided a promoter or an exon, or simply because the gene contains a great deal of TE DNA and some of it is represented in RNA in proportion. Telling these apart means asking what the DNA of the same genes looks like. That comparison is rarely made, in part because attributing a repeat-derived read to a particular locus is itself difficult (Schwarz et al. 2021), and to our knowledge it has not been made in wheat.

We identified TE-derived reads by alignment against the TREP repeat library (release 19), keeping alignments of at least 50 bp, in 311 public libraries covering 14 cultivars and six tissues (White et al. 2025; Table S1) and in 18 young-leaf libraries from six cultivars generated here. The public set yields 489,077 TE-derived reads from 62.2 million reads (0.79%); ours yields 32,603 from a 3.6 million-read sample of 1,075.3 million sequenced pairs (0.91%). Because transposons can carry captured fragments of host genes (Jiang et al. 2004; Zhao et al. 2018; Muyle et al. 2021), reads matching annotated coding sequences were removed throughout, leaving 315,354 and 25,073 reads, respectively (Table S2). On this basis, 17,472 genes, 12.8% of the 136,408 annotated genes, carry TE sequence in their expressed RNA. Five of our six cultivars are also in the public panel, so our libraries test different plants, growth conditions, tissue and sequencing rather than a wider range of genotypes.

The genes carrying that sequence are not a random sample of the genome. Comparing them with control genes matched for both expression level and length, 26 Gene Ontology terms are significant at a 5% false discovery rate, and the strongest are not enrichments but depletions, falling in one coherent group: structural constituent of chromatin 0.14, nucleosome 0.23, chromatin remodeling 0.28, chromatin DNA binding 0.41 (Table S3a, Table S3b). Taken together, the 1,009 genes in this chromatin group are depleted more than twofold relative to the 72,680 annotated genes, with an odds ratio of 0.53 (p = 9.2e-08; Figure 1a). The depletion is below 1 in each of the 14 cultivars analyzed separately, averaging 0.49 and ranging from 0.35 to 0.70, and is significant in 12 of them (Figure 1b). It also grows stronger rather than weaker as the reads behind it are held to stricter mapping: 0.53 for reads with a unique best alignment, 0.46 for reads with at most two genomic matches, and 0.25 for reads with exactly one (Table S4). Multi-mapping is the first objection anyone raises about repeat-derived reads, and the effect is largest where multi-mapping has been eliminated.

**Figure 1.**
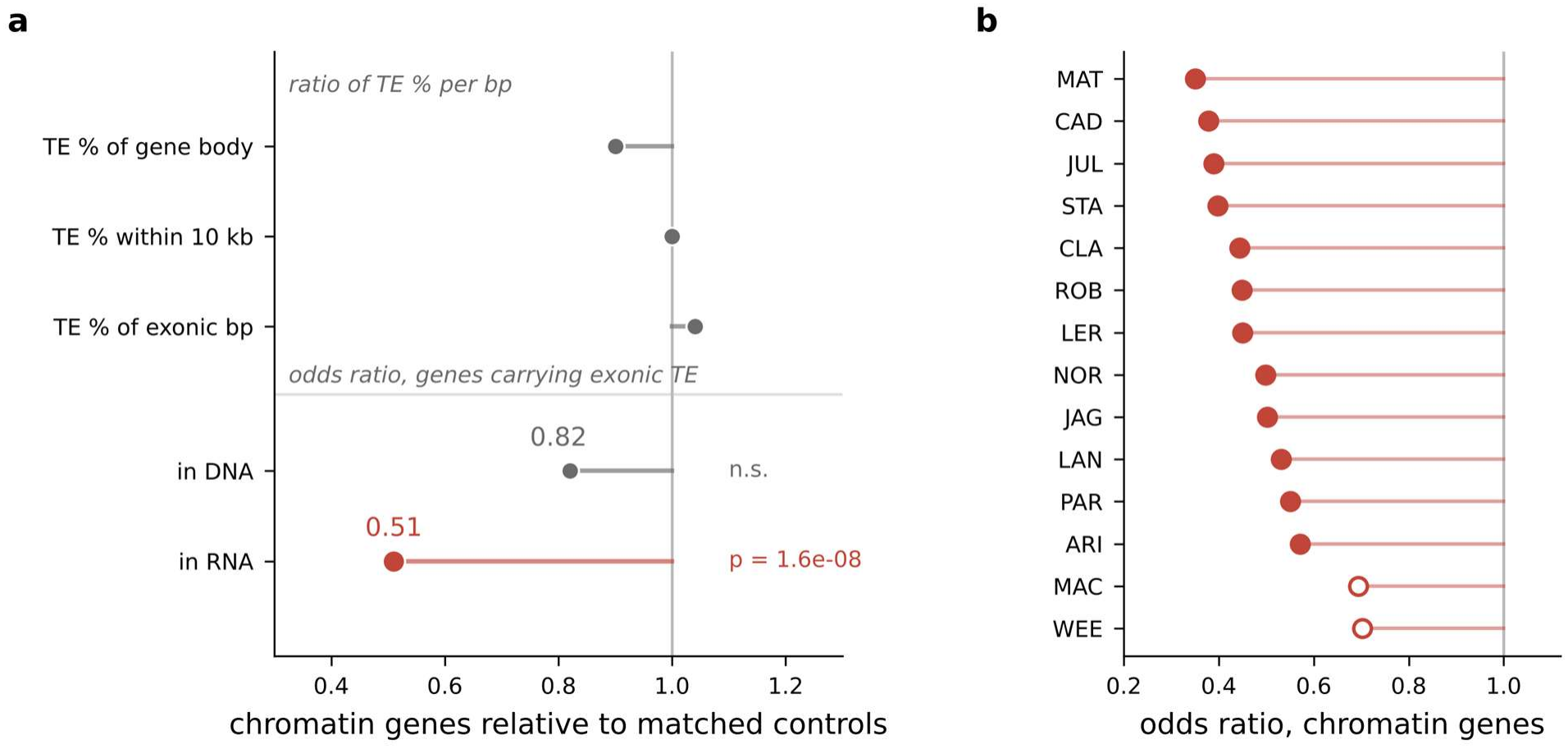
Chromatin genes are depleted of transposable element sequences in RNA but not in DNA across all cultivars. (a) Each point is the ratio of chromatin-related genes to controls jointly matched on expression bin and length decile. Above the rule, TE sequence as a fraction of base pairs from the CLARITE annotation of IWGSC RefSeq v2.1; below the rule, the odds that a gene carries TE sequence in its exons, asked of the genome annotation and then of the reads (the 0.53 quoted in the text is this RNA quantity measured against the full annotated pool instead of matched controls). n = 1,009 chromatin-block genes: GO:0030527, GO:0000786, GO:0006338, GO:0031490, GO:0003682. (b) Odds ratio that a chromatin-block gene carries TE-derived sequence in its transcript against all other genes in the 72,680-gene annotated pool, within each cultivar of the discovery set, ordered by effect size; below 1 means depletion. Filled points are significant at p < 0.05 by a two-sided Wald test on the log odds ratio; open points are not.

In the DNA of those same genes, the depletion is absent. The comparison that matters is the one made the same way at both levels. Asking whether a chromatin gene carries TE sequence in its exons and expressing the answer as an odds ratio against the same matched controls yields 0.82 in the genome annotation, which is not significant (*p* = 0.080), compared with 0.51 in RNA (*p* = 1.6e^-08^). Dividing one by the other leaves 0.62, which the genomic distribution does not account for. Measured instead as a fraction of base pairs, chromatin genes carry TE sequence in their exons at essentially the genome-wide rate, 9.63% against 9.24%; across the whole gene body they sit slightly below average, 19.79% against 22.08%; and in the 10 kb flanking them they are indistinguishable, 49.07% against 48.85% (Figure 1a, Table S5). They are therefore neither spared insertion nor placed in TE-poor neighborhoods. A difference in how easily their elements can be detected would have to work in the opposite direction to explain the result, and it does not: the TE copies in their exons are longer than average (median 10,125 bp against 1,657) and more often complete (40.2% against 17.2%), which should make them easier to see in RNA, not harder.

What separates the two levels becomes clearer from where the reads sit within genes. If TE-derived sequence reaches a poly(A) library largely on transcripts that were captured before splicing finished, it should fall in introns far more often than ordinary reads from the same libraries do. Of 163,337 TE-derived reads placed on genes in the public set, 119,345 (73.1%) lie in introns, giving an intron-to-exon density of 2.05 against 0.098 for a size-matched sample of ordinary reads, a 21-fold difference. In our own libraries, 5,443 of 6,164 placed reads are intronic (88.3%), giving 5.71 against 0.107, a 53-fold difference (Table S6). The ordinary-read comparison is what makes this interpretable: those reads come from the same molecules, so they already carry the genomic excess of TE sequence in introns, whatever unspliced material the libraries contain, and any bias in where reads fall along a transcript. Intron retention has been linked to TE content before, in cotton (Li et al. 2014) and across maize lines (Huang et al. 2015), and in human data it has been treated chiefly as a quantification artifact to be corrected for (Gualandi et al. 2022); readthrough and retention together can account for apparent TE expression in mammals without invoking element promoters at all (Pabis et al. 2024). What has been missing is the comparison that separates the retained sequence from the genome it came from.

The same comparison bears on a third quantity, one our own earlier work obliges us to address. Bariah et al. (2023) found TE insertions concentrated in the 3’ untranslated regions of wheat triads, 371 against 64 in the 5’ region, and the natural expectation is that this asymmetry should be visible in the transcripts. It appears that TE-derived reads are far more common in 3’ than in 5’ untranslated regions (30,008 vs. 7,989), a 2.56-fold excess once the different lengths of the two regions are taken into account. Ordinary reads from the same libraries, however, show the same asymmetry, albeit slightly more (2.85-fold), yielding a ratio of 0.90; in our libraries, the figures are 4.51 and 3.44, yielding 1.31 (Table S7). The two datasets disagree in direction, and both sit close to 1, so the excess tracks the distribution of sequencing coverage along transcripts rather than anything particular to TE sequence, and we report no 3’ UTR effect. The DNA-level asymmetry is itself metric-dependent: on the same reference, the two regions differ 1.79-fold in the number of genes carrying an insertion but only 1.06-fold in insertions per kb, the difference being the greater length of the 3’ regions. An earlier version of this analysis compared the transcript-level ratio with a genomic one rather than with reads from the same libraries, and reported a 3.98-fold excess; that figure is superseded by the comparison given here.

Two of the three signals we examined are therefore properties of how transcripts are processed, and the third is a property of how RNA is sequenced. That TE sequence is scarce in particular classes of genes is not itself new: it has been reported for genes governing development and transcription in humans and their relatives (Mortada et al. 2010), and the insertion and fixation of elements in mammalian introns is known to depend on what a gene does and how strongly it is expressed (Sironi et al. 2006; Correa et al. 2021). Every one of those reports, though, is an observation about DNA. The contribution here is to measure the same gene set at both levels in the same genomes and find that the two disagree, thereby locating the depletion in transcript handling rather than in the history of insertions. A competing account is available, and our data do not exclude it: splicing that continues after release from chromatin produces widespread intron retention in plants (Jia et al. 2020), and under that model the chromatin genes might simply be spliced more completely before capture.

Three limits bear stating. All DNA-level comparisons rest on the Chinese Spring reference; no library in the public panel comes from that cultivar and one of our six does, so the two sets bracket rather than share the concern, but a single genotype still supplies every genomic figure. Assignment of a read to an element superfamily is dependable for the long terminal repeat retroelements and poor for several DNA transposon families (Table S8a, Table S8b), which is why no claim here rests on a superfamily-specific quantity; in particular, these data cannot address whether wheat Helitrons capture host genes, despite the well-documented precedent in rice and maize (Jiang et al. 2004; Zhao et al. 2018; Muyle et al. 2021). And steady-state poly(A) RNA cannot distinguish transcripts that are made less often from transcripts that are degraded faster, which would require nuclear fractionation or metabolic labeling.

Taken together, these results point to splicing rather than initiation as the main determinant of TE representation in wheat mRNA. Where an element sits in the genome determines what can appear in a transcript; whether the surrounding intron is removed determines what actually does appear. The practical consequence is a caution about measurement: an estimate of TE-derived transcription that is not referred either to the TE content of the DNA of the same genes or to ordinary reads from the same libraries is measuring the genome and the spliceosome at once. The two can be distinguished, and in bread wheat, the second accounts for most of the observed variation. The broader implication is that the transcriptional impact of transposable elements in a large, repeat-rich genome is governed less by where elements have inserted than by how completely the transcripts carrying them are processed. Resolving this directly will require nuclear and chromatin-associated RNA, together with long-read sequencing able to establish which introns are retained on individual molecules, measurements that would also show whether the chromatin-gene depletion reported here reflects faster and more complete splicing at those loci.

## Materials and methods

Six bread wheat cultivars (Chinese Spring, Mace, LongReach Lancer, CDC Stanley, Norin 61, Jagger) were grown in a greenhouse at Ben-Gurion University, and leaves were harvested four weeks after germination from three independently grown plants per cultivar. RNA was extracted with the Quick-RNA Plant MiniPrep kit (Zymo Research), assessed on a TapeStation, prepared as directional poly(A) libraries (NEBNext Ultra II), and sequenced on an Illumina NextSeq 2000 (150 bp paired-end, 1,075.3 M read pairs), then trimmed with Trim Galore v0.6.7-1. The 18 libraries generated here are identical to those described in Gribun and Kashkush (2026b). Public libraries are from White et al. (2025); 311 of 368 retrieved runs were included in the analysis (Tables S1 and S2).

Reads were aligned to TREP release 19 using BLASTN, retaining alignments of at least 50 bp, and superfamilies were named after Wicker et al. (2007). Reads matching the RefSeq coding sequence set were removed as possible gene capture. Remaining reads, and a size-matched sample of ordinary reads, were aligned to IWGSC RefSeq v2.1 with minimap2 (preset sr) and assigned to gene compartments built from one representative transcript per gene, the longest coding sequence, divided into 5’ UTR, CDS, 3’ UTR, and intron; each read was counted once, at its first genomic alignment. DNA-level TE content came from the CLARITE annotation of the same assembly (IWGSC 2018). Gene Ontology annotations are the NCBI gene2go table for taxid 4565 (72,680 genes). TE-carrying genes were compared with controls matched jointly on expression bin and length decile, odds ratios combined across strata by the Mantel-Haenszel estimator, and false discovery controlled by Benjamini-Hochberg. Full methods and all intermediate tables are in the supplementary material.

## Data availability

RNA-seq data generated in this study are available as described (Gribun and Kashkush, 2026b). Public libraries analyzed are listed with their accessions in Table S1. All supplementary files are deposited with the manuscript, and each is cited in the text. The authors affirm that all data necessary to confirm the conclusions are present in the article, figures, and supplementary material.

## Acknowledgements

We would like to thank Dr. Vadim Khasdan for his great assistance in the lab work. This work was supported by the Israel Science Foundation (grant 1311/21) to K.K.

## Supplementary material

Eight numbered tables, supplied as ten files, since Tables S3 and S8 each have an “a” and a “b” part. Each is cited in the text at the point its data is used. The contents are listed in the table above

**Table S1**. Discovery run list: 368 poly(A) runs retrieved, of which 311 entered the analysis as itemized in Table S2. All supplementary files are deposited with the manuscript, and each is cited in the text.

**Table S2**. TE read fraction per cultivar and tissue, raw and corrected.

**Table S3a**. GO enrichment against jointly matched controls, all terms with q values.

**Table S3b**. GO enrichment stratified by expression.

**Table S4**. Chromatin odds ratios across multi-mapping strata and in each of the 14 cultivars.

**Table S5**. DNA-level TE content of chromatin genes by compartment, with copy length and completeness.

**Table S6**. Compartment lengths, read counts and densities for all four read sets. **Table S7**. 3′ versus 5′ UTR comparison, including the ordinary-read baseline that removes the effect.

**Table S8a**. Superfamily read origin and gene-capture fraction.

**Table S8b**. Element-edge versus internal position of gene-matching reads, by superfamily.

## Literature Cited

Anderson SN, Stitzer MC, Zhou P, Ross-Ibarra J, Hirsch CD, Springer NM. 2019. Dynamic patterns of transcript abundance of transposable element families in maize. G3 (Bethesda). 9:3673–3682. doi:10.1534/g3.119.400431

Bariah I, Gribun L, Kashkush K. 2023. Transposable elements are associated with genome-specific gene expression in bread wheat. Front Plant Sci. 13:1072232. doi:10.3389/fpls.2022.1072232

Correa M, Lerat E, Birmelé E, et al. 2021. The transposable element environment of human genes differs according to their expression profile. Genome Biol Evol. 13:evab062. doi:10.1093/gbe/evab062

Daron J, Glover N, Pingault L, et al. 2014. Organization and evolution of transposable elements along the bread wheat chromosome 3B. Genome Biol. 15:546. doi:10.1186/s13059-014-0546-4

Gribun L, Kashkush K. 2026a. Transposable elements as modulators of homoeologous gene expression in bread wheat. Plant J. 125:e70679. doi:10.1111/tpj.70679

Gribun L, Kashkush K. 2026b. Cultivar-specific transposable element insertions are associated with both suppression and dominance of homoeolog expression in bread wheat. bioRxiv. doi:10.64898/2026.11.24.768836. Preprint, under review.

Gualandi N, Iperi C, Esposito M, Ansaloni F, Gustincich S, Sanges R. 2022. Meta-analysis suggests that intron retention can affect quantification of transposable elements from RNA-seq data. Biology. 11:826. doi:10.3390/biology11060826

Huang J, Gao Y, Jia H, Liu L, Zhang D, Zhang Z. 2015. Comparative transcriptomics uncovers alternative splicing changes and signatures of selection from maize improvement. BMC Genomics. 16:363. doi:10.1186/s12864-015-1582-5

International Wheat Genome Sequencing Consortium (IWGSC), Appels R, Eversole K, et al. 2018. Shifting the limits in wheat research and breeding using a fully annotated reference genome. Science. 361:eaar7191. doi:10.1126/science.aar7191

Jia J, Long Y, Zhang H, et al. 2020. Post-transcriptional splicing of nascent RNA contributes to widespread intron retention in plants. Nat Plants. 6:780–788. doi:10.1038/s41477-020-0688-1

Jiang N, Bao Z, Zhang X, et al. 2004. Pack-MULE transposable elements mediate gene evolution in plants. Nature. 431:569–573. doi:10.1038/nature02953

Kashkush K, Feldman M, Levy AA. 2003. Transcriptional activation of retrotransposons alters the expression of adjacent genes in wheat. Nat Genet. 33:102–106. doi:10.1038/ng1063

Keidar-Friedman D, Bariah I, Kashkush K. 2018. Genome-wide analyses of miniature inverted-repeat transposable elements reveals new insights into the evolution of the Triticum-Aegilops group. PLoS One. 13:e0204972. doi:10.1371/journal.pone.0204972

Laudencia-Chingcuanco D, Fowler DB. 2012. Genotype-dependent burst of transposable element expression in crowns of hexaploid wheat (Triticum aestivum L.) during cold acclimation. Comp Funct Genomics. 2012:232530. doi:10.1155/2012/232530

Li Q, Xiao G, Zhu Y-X. 2014. Single-nucleotide resolution mapping of the Gossypium raimondii transcriptome reveals a new mechanism for alternative splicing of introns. Mol Plant. 7:829–840. doi:10.1093/mp/sst175

Mortada H, Vieira C, Lerat E. 2010. Genes devoid of full-length transposable element insertions are involved in development and in the regulation of transcription in human and closely related species. J Mol Evol. 71:180–191. doi:10.1007/s00239-010-9376-5

Muyle A, Seymour D, Darzentas N, et al. 2021. Gene capture by transposable elements leads to epigenetic conflict in maize. Mol Plant. 14:237–252. doi:10.1016/j.molp.2020.11.003

Pabis M, Barardo M, Sirbu A, et al. 2024. A concerted increase in readthrough and intron retention drives transposon expression during aging and senescence. eLife. 12:RP87811. doi:10.7554/eLife.87811

Schwarz R, Koch P, Wilbrandt J, Hoffmann S. 2021. Locus-specific expression analysis of transposable elements. Brief Bioinform. 23:bbab417. doi:10.1093/bib/bbab417

Sironi M, Menozzi G, Comi GP, et al. 2006. Gene function and expression level influence the insertion/fixation dynamics of distinct transposon families in mammalian introns. Genome Biol. 7:R120. doi:10.1186/gb-2006-7-12-r120

White B, Lux T, Rusholme-Pilcher R, et al. 2025. De novo annotation reveals transcriptomic complexity across the hexaploid wheat pan-genome. Nat Commun. 16:8538. doi:10.1038/s41467-025-64046-1

Wicker T, Sabot F, Hua-Van A, et al. 2007. A unified classification system for eukaryotic transposable elements. Nat Rev Genet. 8:973–982. doi:10.1038/nrg2165

Xie Y, Ying J, Li X, et al. 2023. Transposable element-initiated enhancer-like elements generate the subgenome-biased spike specificity of polyploid wheat. Nat Commun. 14:7465. doi:10.1038/s41467-023-42771-9

Zhang H, Li G, Liu Y, et al. 2022. Transposable elements orchestrate subgenome-convergent and -divergent transcription in common wheat. Nat Commun. 13:6940. doi:10.1038/s41467-022-34290-w

Zhao D, Hamilton JP, Vaillancourt B, et al. 2018. The unique epigenetic features of Pack-MULEs and their impact on chromosomal base composition and expression spectrum. Nucleic Acids Res. 46:2380–2397. doi:10.1093/nar/gky025

